# Missing predictable speech enhances word-specific semantic representations and expands lexical representational geometry

**DOI:** 10.64898/2026.11.29.769994

**Authors:** Baihan Lyu, Guowei Wu, Xiuyi Wang, Yi Du

## Abstract

Language comprehension relies on linguistic context to recover meaning when sensory input is incomplete. Although the brain can predict missing linguistic information, how sensory omission of predictable information affects the content and organization of neural representations remains unclear. Here, we used functional magnetic resonance imaging (fMRI) to investigate how the omission of predictable words influences cortical activity and representational geometry during speech comprehension. Twenty-nine native Chinese speakers listened to familiar four-character idioms in which the final character was either presented as expected or acoustically omitted. The preceding characters strongly constrained the ending, allowing the missing character to be retrieved from context and semantic memory. Missing endings elicited greater activation in temporal, frontal, and motor-related cortical regions, whereas complete idioms produced stronger responses in primary auditory cortex. Searchlight representational similarity analysis, with separate models of target-word phonology, target-word semantics, and whole-idiom semantics, showed stronger target-word phonological representation in auditory cortex when the word was heard. When the word was missing, target-word semantics explained more unique neural variance in the angular and inferior frontal gyri beyond whole-idiom meaning, indicating enhanced word-specific semantic representation. Geometry analyses further showed that lexical representations of missing words were more wildly separated in a shared low-dimensional neural space, with larger within- and between-category distances and expanded convex-hull surface areas. Multivariate decoding showed a generally consistent, though not uniformly significant, advantage for missing-word representations. Together, these findings suggest that missing predictable speech enhances word-specific semantic representations and expands lexical representational geometry, revealing how linguistic context may support semantic recovery and differentiation when sensory evidence is absent.

## 2. Introduction

Language comprehension relies not only on incoming sensory information but also on predictions derived from prior linguistic context. When listening to speech, the brain continuously uses contextual information to anticipate upcoming sounds, words, and meanings (Goldstein et al., 2025; Huth et al., 2016; Schrimpf et al., 2021). Such predictions become particularly important when sensory information is incomplete or unavailable. For example, listeners can often identify missing speech sounds or words based on the surrounding context, a phenomenon broadly associated with perceptual restoration (Warren, 1970; Samuel, 1987). Neural evidence further suggests that linguistic predictions can activate representations of expected information even in the absence of corresponding sensory input (Leonard et al., 2016; Wang et al., 2018). These findings demonstrate the brain’s capacity to use prior knowledge to compensate for incomplete speech. However, how the absence of sensory input affects the neural representation of the missing linguistic information remains incompletely understood.

One possibility is that linguistic context supports the reinstatement of semantic information associated with a missing word. Previous studies have shown that highly constraining contexts can evoke neural representations of specific expected words before they are physically presented (Lyu et al., 2016; Wang et al., 2018). Familiar expressions provide a particularly useful context for examining this process because their conventional structure strongly constrains the identity of upcoming words. When the final word of a familiar expression is omitted, listeners may retrieve the expected ending from long-term memory. However, recognizing an incomplete expression does not necessarily imply that the semantic information associated with its individual missing word is represented. The brain might instead retrieve the overall meaning of the expression without separately representing the missing word’s semantic content. Distinguishing these possibilities requires examining whether neural activity reflects the semantic properties of the missing word beyond those associated with the complete expression. Moreover, it remains unclear whether such word-specific semantic information becomes more or less prominent when the word must be inferred from context rather than perceived through sensory input.

Beyond the content of neural representations, an additional question concerns how missing information affects their organization. Neural representations can be characterized by their representational geometry, which describes the relationships among stimuli based on similarities or distances between neural activity patterns (Kriegeskorte et al., 2008; Kriegeskorte & Kievit, 2013). Previous studies have shown that representational geometry is not fixed but can vary with cognitive demands and processing states. For example, attention can alter the organization of semantic representations during natural vision, expanding the representational space associated with behaviorally relevant categories (Çukur et al., 2013). More recently, neural representations of words have been shown to retain related structures across different forms of speech processing while differing in their representational scale (Kunz et al., 2025). These findings raise the possibility that internally retrieved word meanings may be organized differently from those supported by direct sensory input. In particular, when a predictable word is omitted, its internally generated representation may show greater separation from other word representations, potentially supporting the differentiation of meanings in the absence of external evidence. Whether sensory omission is associated with such changes in semantic representational geometry during language comprehension remains unclear.

Here, we investigated how the omission of predictable words affects cortical activity, semantic representations, and their neural geometry during spoken language comprehension. Twenty-nine native Chinese speakers listened to familiar four-character Chinese idioms in which the final character was either presented as expected or omitted (see Fig. 1A). Because the preceding characters strongly constrained the identity of the final word, the missing information could be retrieved from linguistic context. We first compared cortical responses between the two conditions to identify regions sensitive to sensory omission. We then used searchlight representational similarity analysis to examine the contributions of target-word phonology and semantics to local neural activity patterns, while accounting for the semantic relationships among complete idioms (see Fig. 1C). Finally, we characterized the representational geometry of the target words using dimensionality reduction, pairwise distances, and multivariate decoding (see Fig. 1D). We hypothesized that sensory omission would enhance the neural representation of specific missing-word meanings and be accompanied by greater separation among these representations. By examining both the content and geometry of neural representations, this study aimed to clarify how linguistic context supports the representation of meaning when predictable sensory information is unavailable.

**Figure 1.**
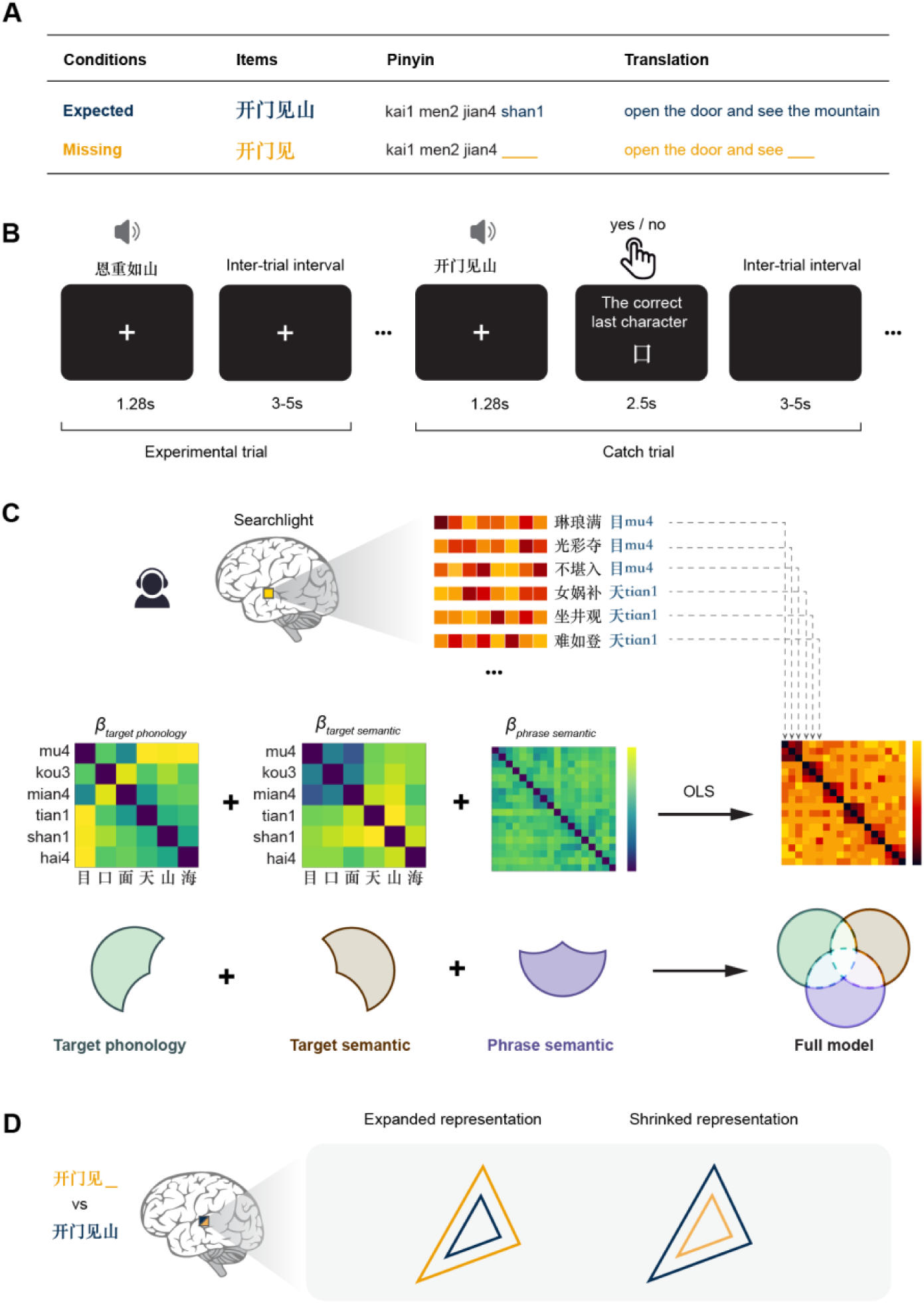
Experimental design and analysis framework for investigating neural representations of missing words. (A) Example stimuli from the Expected and Missing conditions. Participants listened to familiar four-character Chinese idioms, with the final character either presented (Expected) or omitted (Missing). The example idiom ”开门见山“ literally means “open the door and see the mountain.” The omitted character 山 (shān, “mountain”) could be retrieved from the preceding linguistic context. (B) Experimental procedure. Participants listened to spoken idioms during 1.28-s stimulus intervals, separated by 3–5-s intertrial intervals. On occasional catch trials, participants judged whether a visually presented character matched the final character of the preceding idiom. Each of eight functional runs included 18 idioms presented in three conditions (Expected, Missing, and Unexpected); the present analyses focused on Expected and Missing. (C) Searchlight regression-based representational similarity analysis (RSA). Neural representational dissimilarity matrices (RDMs) were modeled using three predictors: target-word phonology, target-word semantics, and whole-idiom semantics. The unique contribution of each predictor was quantified as the difference in explained variance (ΔR^2^) between the full model and a reduced model excluding that predictor. These contributions were compared between conditions to identify cortical regions showing differential representations of phonological and semantic information. (D) Representational geometry analysis. Regions of interest (ROIs) were defined based on condition differences in the unique contribution of target-word semantics. Neural activity patterns associated with the target words were projected into a shared three-dimensional space using principal component analysis (PCA), allowing comparison of representational distances and convex-hull surface areas between conditions. Multivariate decoding was additionally used to assess the discriminability of target-word representations.

## 3. Results

### 3.1. Sensory omission recruits distinct cortical regions during speech comprehension

We first examined how the omission of a predictable word affected cortical activity during spoken language comprehension. Twenty-nine native Chinese speakers listened to familiar four-character Chinese idioms in which the final character was either presented as expected (Expected condition) or omitted (Missing condition; Fig. 1A). The first three characters provided a highly constraining linguistic context, allowing listeners to retrieve the expected ending even when it was not physically presented.

Whole-brain univariate analysis revealed distinct patterns of cortical activation between the two conditions (Fig. 2A). The Expected condition elicited greater BOLD responses in primary auditory cortex, consistent with the presence of acoustic input corresponding to the final character. In contrast, the Missing condition evoked greater responses in the superior temporal gyrus (STG), precentral gyrus (PreCG), and dorsomedial prefrontal cortex (dmPFC). Thus, although omitting the final character reduced the available auditory information, it was accompanied by increased activity in several cortical regions beyond primary auditory cortex.

**Figure 2.**
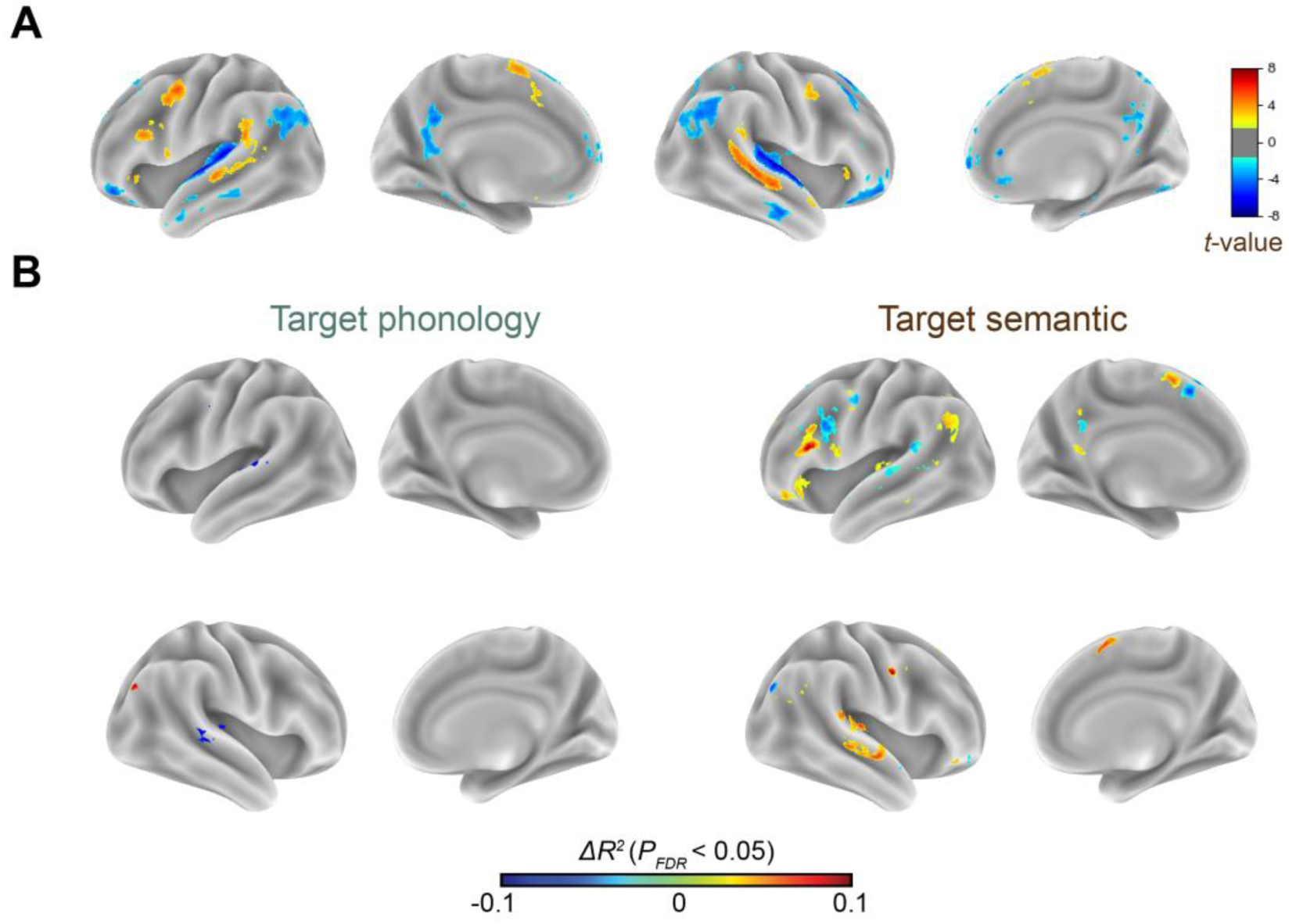
Sensory omission alters cortical activation and enhances word-specific semantic representations. **(A)** Whole-brain univariate contrast between the Missing and Expected conditions. The Missing condition elicited greater BOLD responses in the superior temporal gyrus, precentral gyrus, and dorsomedial prefrontal cortex, whereas the Expected condition elicited greater responses in primary auditory cortex. Warm and cool colors indicate greater responses in the Missing and Expected conditions, respectively. The color scale represents *t* values. **(B)** Surface-based searchlight representational similarity analysis (RSA) revealed stronger representations of target-word phonology in primary auditory cortex in the Expected condition, but stronger representations of target-word semantics in the angular gyrus and inferior frontal gyrus in the Missing condition. Maps show Missing − Expected differences in the unique variance explained (ΔR^2^) by target-word phonology (left) and semantics (right), after accounting for the other linguistic predictors, including whole-idiom semantics. Warm and cool colors indicate greater ΔR^2^ in the Missing and Expected conditions, respectively. Results are thresholded at FDR-corrected *q* < 0.05 within the univariate mask.

These results indicate that the absence of a predictable word alters the distribution of cortical activity during speech comprehension. The stronger responses in temporal, frontal, and motor-related regions suggest that processing incomplete linguistic input engages cortical systems beyond those primarily driven by the auditory signal.

### 3.2. Sensory omission enhances word-specific semantic representations

We next investigated whether the altered cortical responses were accompanied by changes in the linguistic information represented in local neural activity patterns. Specifically, we asked whether the absence of a predictable word affected the relative contributions of phonological and semantic information, and whether the representation of an omitted word reflected its specific meaning beyond the meaning of the entire idiom.

To address these questions, we performed surface-based searchlight representational similarity analysis (RSA). For each condition, we constructed neural representational dissimilarity matrices (RDMs) from the activity patterns elicited by the 18 idioms. Three linguistic models were used to explain these neural patterns: target-word phonology, target-word semantics, and whole-idiom semantics. Multiple regression RSA allowed us to quantify the unique contribution of each linguistic feature after accounting for the others. Target-word phonology and whole-idiom semantics each explained significant unique variance in both conditions. For target-word semantics, significant vertices were present in the Missing condition, whereas no vertices survived FDR correction in the Expected condition (Fig. S1).

The direct comparison between conditions revealed a dissociation between phonological and semantic representations (Fig. 2B). In primary auditory cortex, target-word phonology explained more unique variance in the Expected condition than in the Missing condition. Conversely, in the angular gyrus (AG) and inferior frontal gyrus (IFG), target-word semantics accounted for more unique variance in the Missing condition than in the Expected condition. These findings indicate that the availability of auditory input influences which linguistic features are most strongly reflected in cortical activity patterns.

Importantly, the enhanced semantic representation in the Missing condition was specific to the target word rather than being fully explained by the meaning of the complete idiom. The regression model included whole-idiom semantics as a separate predictor, allowing us to isolate the contribution of target-word semantics beyond semantic relationships among the idioms themselves. The greater unique variance explained by target-word semantics in the AG and IFG therefore indicates that cortical activity during incomplete idiom comprehension retained information about the particular word that was omitted.

Together, these results suggest that when a predictable word is absent, linguistic context supports the reinstatement of its semantic information. Rather than simply weakening linguistic representations, sensory omission was associated with a shift from stronger phonological representations in auditory cortex toward a greater contribution of word-specific semantic information in higher-order cortical regions.

### 3.3. Sensory omission increases the separation of word representations in neural semantic space

Having established that the omission of a predictable word enhances the neural representation of its specific semantic information, we next asked whether sensory omission also alters the organization of these representations. In particular, we examined whether the neural representations of missing words differed in their spatial separation from those elicited by physically presented words.

We first focused on the left angular gyrus (L-AG), where searchlight RSA showed a greater contribution of target-word semantics in the Missing condition. We defined a surface-based region of interest (ROI) with an 8-mm radius centered on the vertex exhibiting the largest Missing–Expected difference in semantic Δ*R*^2^. For each condition, activity patterns were averaged across the three idioms sharing each target word, yielding neural representations of six target words. We then constructed a 6 × 6 neural RDM using pairwise correlation distances between these representations (Fig. 3A). The mean pairwise dissimilarity, measured as one minus the Pearson correlation, did not differ significantly between conditions.

**Figure 3.**
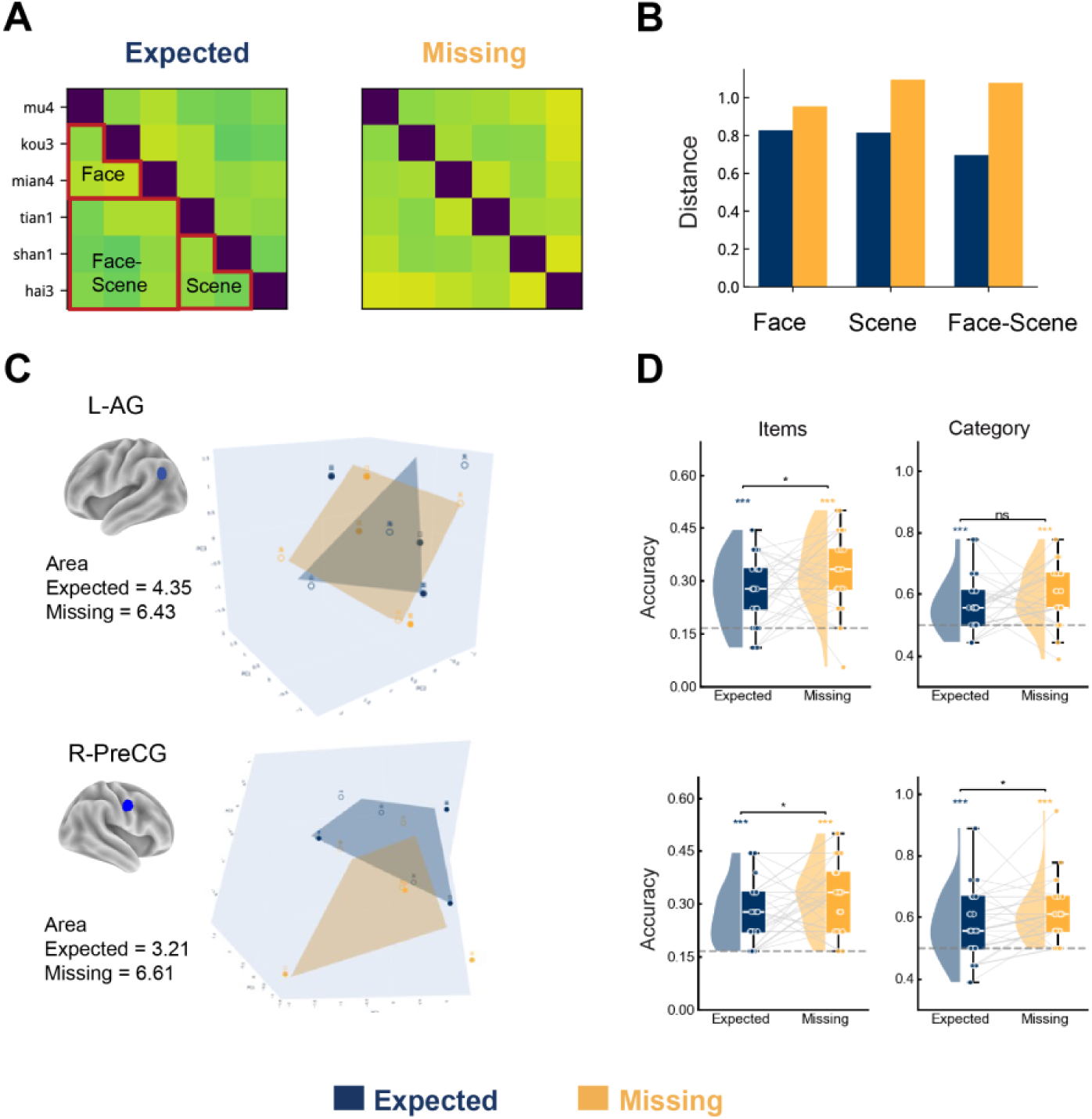
Sensory omission increases the separation and discriminability of target-word representations. **(A)** Neural representational dissimilarity matrices (RDMs) for the six target words in the left angular gyrus (L-AG). Red outlines indicate within-category and between-category word pairs. Mean dissimilarity did not differ significantly between conditions. **(B)** Target-word representations showed greater separation in the Missing condition than in the Expected condition, both within and between semantic categories. **(C)** The Missing condition exhibited larger representational spaces in the L-AG and right precentral gyrus (R-PreCG), as reflected by greater convex-hull surface areas. **(D)** Decoding accuracy for target-word identity and semantic category was generally higher in the Missing condition, although not all comparisons reached statistical significance. Dashed lines indicate chance-level accuracy. Blue and orange denote the Expected and Missing conditions, respectively.

We next examined the representational geometry of these words in a shared three-dimensional space obtained using principal component analysis (PCA). In this space, target-word representations were more widely separated in the Missing condition than in the Expected condition (Fig. 3B–C). To determine whether this difference reflected separation between broad semantic categories or distinctions among individual words, we compared Euclidean distances among three face-related words (eye, mouth, and face), among three scene-related words (sky, mountain, and sea), and between words from the two categories. Mean distances were larger in the Missing condition for all three types of comparisons (Fig. 3B). Thus, the increased separation extended to individual words within the same semantic category, rather than being restricted to the distinction between face-related and scene-related concepts.

To further characterize the spatial extent of these representations, we calculated the convex-hull surface area formed by the six target words in the shared three-dimensional space. In the L-AG, the surface area increased from 4.35 in the Expected condition to 6.43 in the Missing condition (Fig. 3C). A similar pattern was observed in the right precentral gyrus (R-PreCG), where the convex-hull surface area was approximately twice as large in the Missing condition. These findings indicate that missing-word representations occupied a more widely dispersed region of the low-dimensional neural space.

Finally, we investigated whether the greater representational separation was accompanied by increased discriminability of the target words. Support vector machine (SVM) classifiers were used to decode individual target-word identities (six-way classification) and semantic category membership (face-related versus scene-related words). In both the L-AG and R-PreCG, decoding accuracy was numerically higher in the Missing condition than in the Expected condition for both word identity and semantic category (Fig. 3D), although not all condition differences reached statistical significance.

Together, these findings suggest that the absence of predictable sensory input is associated not only with enhanced semantic representations of missing words but also with greater separation among these representations in a low-dimensional neural space. The increased within-category and between-category distances, larger convex-hull surface areas, and accompanying decoding trends are consistent with enhanced representational differentiation when word meanings are retrieved from linguistic context.

## 4. Discussion

The present study shows that omitting a predictable word changes both the content and geometry of neural representations during speech comprehension. While physically presented words were associated with stronger phonological representations in auditory cortex, missing words showed enhanced word-specific semantic representations in higher-order cortical regions. Moreover, omitted words were more widely separated in a shared low-dimensional neural space. These findings suggest that linguistic context supports the recovery of missing-word meanings and modulates how these meanings are represented in the brain.

Previous studies have shown that linguistic context can activate representations of expected speech sounds and words even before they are presented (Lyu et al., 2016; Wang et al., 2018). Our findings extend this work by showing that the omission of a predictable word enhances neural information about its specific meaning beyond the semantics of the complete expression. This effect was particularly evident in the angular gyrus and inferior frontal gyrus, regions implicated in semantic retrieval and selection (Davey et al., 2015; Krieger-Redwood & Jefferies, 2014). Thus, when sensory input is unavailable, familiar linguistic context may support comprehension by reinstating semantic information associated with the expected word, rather than merely activating the overall meaning of the expression.

Beyond semantic reinstatement, our findings suggest that sensory omission affects the organization of neural representations. Previous research has demonstrated that representational geometry can vary with cognitive demands, including attention to semantic categories (Çukur et al., 2013) and different forms of speech processing (Kunz et al., 2025). Similarly, we observed greater separation among omitted-word representations in a shared low-dimensional neural space, extending to distinctions within and between semantic categories. This pattern suggests that internally retrieved meanings may receive greater representational emphasis when direct sensory evidence is absent.

One possible interpretation is that greater representational separation helps maintain distinctions among word meanings during context-dependent comprehension. However, because correlation-based dissimilarity did not differ significantly between conditions, the observed expansion may reflect changes in representational scale rather than a reorganization of relative semantic relationships. The present findings therefore suggest a potential form of semantic compensation without establishing that increased separation directly improves comprehension.

Several limitations should be acknowledged. The temporal resolution of fMRI does not distinguish anticipatory prediction from retrieval or maintenance following omission. In addition, the geometry analyses involved only six target words and relied on low-dimensional projections and ROIs selected from the same dataset. Future studies using more diverse linguistic materials and independent representational analyses could clarify the generality of these effects.

In summary, the present study suggests that sensory omission of predictable speech are accompanied by enhanced representations of specific word meanings and greater separation among their representational geometry. These findings highlight a potential role of representational differentiation in supporting semantic processing when linguistic information must be predicted and recovered from context.

## 5. Methods

### 5.1. Participants

Thirty healthy young adults were recruited for the fMRI experiment. One participant was excluded because of a technical problem during scanning, leaving 29 participants in the final analyses (19 women; mean age = 21.4 years). All participants were right-handed native Chinese speakers with no history of neurological disorders. Normal hearing was confirmed by pure-tone audiometry, with average hearing thresholds below 25 dB HL across frequencies from 250 to 8000 Hz. All participants provided written informed consent before the experiment. The study was approved by the Ethics Committee of the Institute of Psychology, Chinese Academy of Sciences.

### 5.2. Experimental design and stimuli

The experiment was designed to investigate how the omission of a predictable word affects its neural representation during spoken language comprehension. We used familiar four-character Chinese idioms, in which the first three characters strongly constrained the identity of the final character (Fig. 1A). The final character served as the target word and was either presented as expected (Expected condition) or omitted (Missing condition). A third condition, in which an unexpected ending was presented (Unexpected condition), was also included in the experiment but was not analyzed in the present study.

To examine word-specific semantic representations across different linguistic contexts, we selected idioms ending with six concrete Chinese characters: 目 (eye), 口 (mouth), 面 (face), 天 (sky), 山 (mountain), and 海 (sea). These characters belonged to two broad semantic categories: face-related and scene-related words. Each target character appeared as the final character of three different idioms, yielding 18 idioms in total.

A separate behavioral pretest was conducted to select idioms in which each target character retained a relatively consistent meaning across contexts. For each target character, we initially selected four to nine commonly used idioms. Thirty participants from Nanjing Normal University rated the semantic similarity of the target character across all pairs of idioms sharing that character. Ratings were made on a seven-point scale ranging from 1 (completely different) to 7 (highly similar). For each target character, the three idioms showing the highest semantic consistency were selected for the fMRI experiment.

### 5.3. Experimental procedure

Before scanning, participants completed a cloze task involving all 18 idioms to confirm their familiarity with the expressions and their expected endings. They also underwent pure-tone audiometry to assess hearing sensitivity. During scanning, participants listened to the idioms through MRI-compatible earphones while fixating on a central cross (Fig. 1B). Auditory stimuli were presented at approximately 80 dB sound pressure level, calibrated using a sound level meter (Larson-Davis Model 831, Depew, NY) coupled to the MRI-compatible earphones.

The experiment used an event-related design. Each trial contained a 1.28-s stimulus presentation interval, followed by a jittered intertrial interval of 3–5 s. On experimental trials, participants listened passively to the auditory stimuli. On occasional catch trials, a Chinese character appeared on the screen for 2.5 s after the auditory stimulus. Participants indicated whether this character matched the expected final character of the preceding idiom by pressing one of two response buttons. Each functional run contained 66 trials presented in random order. The 18 idioms were each presented once in each of the three experimental conditions, yielding 54 experimental trials per run. The remaining 12 trials were catch trials, which encouraged participants to attend to the target characters and were excluded from the present analyses. Participants completed eight functional runs. A T1-weighted anatomical scan was acquired between the fourth and fifth runs, and additional anatomical imaging was performed after the eighth run. The entire scanning session lasted approximately 1.5 hours.

### 5.4. MRI data acquisition

MRI data were acquired on a 3-T Siemens MAGNETOM Prisma scanner equipped with a 64-channel head coil. The scanning session included a field map, a resting-state fMRI run, eight task-fMRI runs, T1-weighted anatomical imaging, diffusion-weighted imaging, and T2-weighted anatomical imaging.

Functional images were acquired using a multiband echo-planar imaging sequence with the following parameters: repetition time (TR) = 2000 ms, echo time (TE) = 30 ms, flip angle = 90°, field of view = 192 mm, and isotropic voxel size = 2 mm. Each volume contained 60 interleaved slices with a 96 × 96 acquisition matrix. Each task-fMRI run contained 198 volumes, except for the first three participants, whose runs contained 195 volumes because a 6-s blank interval at the end of the run was omitted. A gradient-recalled echo field map with reversed phase encoding was acquired before the functional runs to support susceptibility distortion correction. T1-weighted anatomical images were acquired using a magnetization-prepared rapid gradient-echo (MPRAGE) sequence with TR = 2300 ms, TE = 2.98 ms, inversion time = 900 ms, flip angle = 9°, field of view = 256 mm, and isotropic voxel size = 1 mm. T2-weighted images were acquired with TR = 3200 ms, TE = 562 ms, field of view = 256 mm, and slice thickness = 0.8 mm.

### 5.5. fMRI preprocessing and estimation of neural responses

To prepare the functional data for cortical activation and multivariate representational analyses, we preprocessed the task-fMRI images using fMRIPrep (version 22.0.3) in combination with the Human Connectome Project (HCP) pipelines. The preprocessed BOLD time series were projected onto the cortical surface and resampled to the standard fsLR 32k mesh, containing approximately 32,000 vertices per hemisphere (Glasser et al., 2013).

For the univariate analysis, we applied spatial smoothing with a 4-mm kernel to the surface-based BOLD time series. Participant-level general linear models (GLMs) were fitted using Python package *Nilearn* to estimate cortical responses to the experimental conditions. Contrast maps were then generated to compare BOLD responses between the Missing and Expected conditions.

For multivariate analyses, we estimated single-trial responses from the unsmoothed surface-based time series using GLMsingle (Prince et al., 2022). GLMsingle was run with its default settings across four model stages. An initial model estimated stimulus-related responses, followed by selection of the best-fitting hemodynamic response function for each vertex. Data-derived nuisance regressors were then incorporated using GLMdenoise, and fractional ridge regression was applied to regularize the response estimates. The resulting beta maps provided an estimate of cortical activity for each presentation of an idiom and were used in the subsequent representational analyses.

### 5.6. Searchlight regression-based representational similarity analysis

We used surface-based searchlight representational similarity analysis (RSA) to determine how phonological and semantic information about the target words was represented across the cortex. In particular, we aimed to isolate the contribution of target-word semantics from that of the complete idiom, allowing us to assess whether cortical activity reflected information about the specific missing word beyond the overall meaning of the expression (Fig. 1C). The searchlight analysis was restricted to a cortical mask containing vertices that showed task-related activation or differences in activation between experimental conditions in the univariate analysis.

For each participant and condition, we first averaged the single-trial beta estimates across the eight runs to obtain one cortical activity pattern for each of the 18 idioms. At each searchlight location, activity patterns were extracted from vertices within an 8-mm surface radius of the center vertex. Pairwise neural dissimilarities were calculated as one minus the Pearson correlation between the activity patterns of each pair of idioms. This produced an 18 × 18 neural representational dissimilarity matrix (RDM) for each searchlight and condition.

To characterize the linguistic information reflected in these neural RDMs, we constructed three predictor RDMs describing target-word phonology, target-word semantics, and whole-idiom semantics. The target-word phonology RDM represented phonological differences among the six target characters. Each character was converted to pinyin using pypinyin and subsequently transcribed into the International Phonetic Alphabet using Pinyin2IPA. Pairwise phonological distances were calculated using a modified version of DimSim.

The target-word semantics RDM captured semantic relationships among the six target characters. Semantic representations were obtained from 300-dimensional Chinese word2vec embeddings, which were used to construct pairwise semantic dissimilarities. The whole-idiom semantics RDM was constructed to account for semantic relationships among the complete expressions. Idiom representations were extracted from layer 35 of Qwen3-8B. This layer was selected after comparing representations across layers, based on its ability to capture semantic similarity between idioms and their synonyms while distinguishing among the experimental idioms.

For each participant, condition, and searchlight, we fitted a multiple regression model in which the neural RDM was predicted by the three linguistic RDMs. The unique contribution of each predictor was quantified as the difference in explained variance between the full model and a reduced model excluding that predictor:

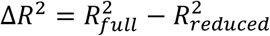

For example, to estimate the unique contribution of target-word semantics, the reduced model included target-word phonology and whole-idiom semantics but excluded target-word semantics. This approach allowed us to quantify semantic information associated with the target word after accounting for the other linguistic predictors.

We estimated ΔR^2^ separately for each of the three predictors in the Missing and Expected conditions (Fig. S1). For the target-word phonology and target-word semantics contrasts shown in Fig. 2B, we subtracted the Expected map from the Missing map for each predictor. To evaluate statistical significance, we generated 1,000 null estimates for each predictor at each participant-level searchlight by permuting the predictor of interest and recalculating ΔR^2^. False discovery rate (FDR) correction was applied across vertices within the univariate mask.

### 5.7. Representational geometry analysis

To examine whether sensory omission changed the organization of target-word representations, we characterized their representational geometry within regions showing condition-dependent differences in target-word semantics (Fig. 1D). We focused on the left angular gyrus (L-AG) and right precentral gyrus (R-PreCG), using surface-based regions of interest (ROIs) identified from the Missing–Expected contrast in semantic ΔR^2^. Each ROI was defined with an 8-mm surface radius around the corresponding peak vertex.

For each participant and ROI, we extracted the unsmoothed activity patterns associated with the 18 idioms, averaged across runs. Within each condition, we then averaged the activity patterns of the three idioms sharing the same target character. This yielded six target-word representations per condition, each defined by its activity pattern across the vertices of the ROI.

We first examined the similarity structure of these representations by constructing a 6 × 6 neural RDM for each condition. Pairwise dissimilarity was measured as one minus the Pearson correlation between target-word activity patterns. Mean dissimilarity was then compared between the Expected and Missing conditions.

To examine the spatial separation of target-word representations, we used principal component analysis (PCA) to construct a shared low-dimensional representational space. For each participant and ROI, PCA was first applied to the target-word activity patterns, retaining the minimum number of components required to explain at least 95% of the variance. The resulting participant-specific representations were concatenated along the component dimension while preserving the correspondence between target words and conditions. A subsequent PCA projected the combined representations into a shared three-dimensional space, allowing distances between word representations to be compared across conditions.

Within this shared space, we calculated Euclidean distances between the six target words. To distinguish separation within semantic categories from separation between categories, word pairs were grouped into three types: face–face pairs (eye, mouth, and face), scene–scene pairs (sky, mountain, and sea), and face–scene pairs. Mean distances were calculated separately for each pair type and condition.

We further quantified the spatial extent of the representations by constructing a three-dimensional convex hull around the six target-word representations in each condition. The surface area of each convex hull was calculated to characterize the dispersion of word representations in the shared space. Convex-hull surface areas were then compared between the Expected and Missing conditions.

### 5.8. Multivariate decoding analysis

To assess whether the differences in representational geometry were accompanied by differences in the discriminability of target words, we performed multivariate decoding analyses within the L-AG and R-PreCG ROIs. Support vector machine (SVM) classifiers were used to evaluate two aspects of the representations: individual target-word identity and semantic category membership. Word identity was assessed using six-way classification among the six target characters, whereas semantic category membership was assessed using binary classification between face-related and scene-related words. Decoding accuracy was evaluated separately for the Expected and Missing conditions and compared between conditions within each ROI. Chance-level accuracy was 1/6 for the identification of target word and 1/2 for classification between the semantic category of the target word (i.e. face or scene).

## Author Contributions

Conceptualization, B.L, Y.D; Investigation, B.L; Formal Analysis, B.L, G.W; Methodology, B.L, G.W, X.W, Y.D; Validation, B.L, G.W, X.W; Visualization, B.L; Funding Acquisition, Y.D.; Supervision, Y.D.; Project administration, Y.D.; Writing - Original Draft, B.L;Writing – review & editing, X.W, Y.D.

## Acknowledgments

This study was supported by the Science and Technology Innovation 2030-Brain Science and Brain-inspired AI Major Project (STI 2030—Major Project No. 2021ZD0201500).

## Ethics Statement

This study was approved by the Ethics Committee of the Institute of Psychology, Chinese Academy of Sciences (H21077). Informed consent was obtained from all participants involved in the study.

