## Supplemental Figure 1 for "Missing predictable speech enhances word-specific semantic representations and expands lexical representational geometry"

Yi Du, State Key Laboratory of Cognitive Science and Mental Health, Institute of Psychology, Chinese Academy of Sciences, Beijing, China, 16 Lingui Road, Chaoyang, Beijing 100101, China (e-mail: duyi@psych.ac.cn)


**Author Contributions**:

Conceptualization, B.L, Y.D; Investigation, B.L; Formal Analysis, B.L, G.W; Methodology, B.L, G.W, X.W, Y.D; Validation, B.L, G.W, X.W; Visualization, B.L; Funding Acquisition, Y.D.; Supervision, Y.D.; Project administration, Y.D.; Writing - Original Draft, B.L;Writing – review & editing, X.W, Y.D.

**Competing Interest Statement:**

The authors declare no competing interests.


**Acknowledgments**

This study was supported by the Science and Technology Innovation 2030- Brain Science and Brain-inspired AI Major Project (STI 2030—Major Project No. 2021ZD0201500).

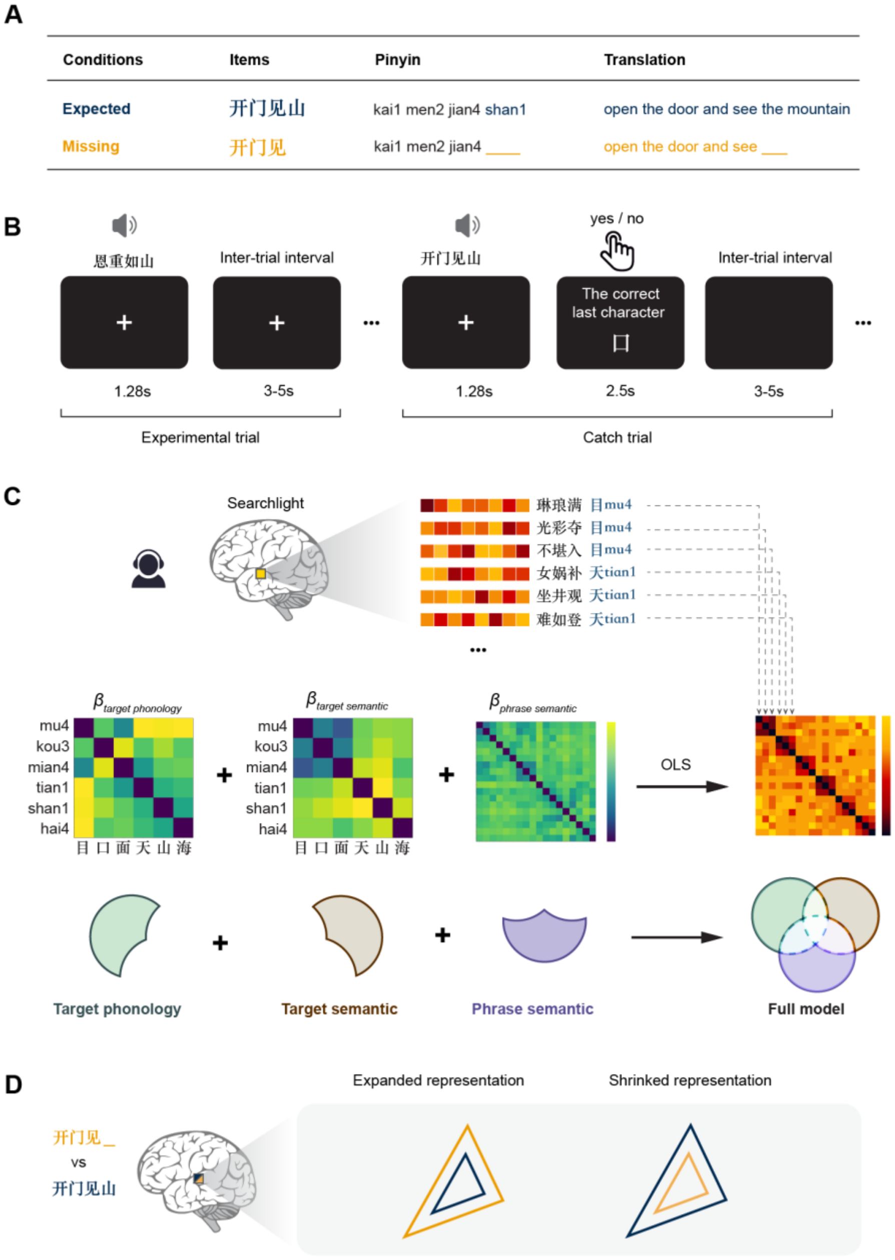


**Figure 1. Experimental design and analysis framework for investigating neural representations of missing words.** (A) Example stimuli from the Expected and Missing conditions. Participants listened to familiar four-character Chinese idioms, with the final character either presented (Expected) or omitted (Missing). The example idiom ”开门见山“ literally means “open the door and see the mountain.” The omitted character 山 (shān, “mountain”) could be retrieved from the preceding linguistic context. (B) Experimental procedure. Participants listened to spoken idioms during 1.28-s

stimulus intervals, separated by 3–5-s intertrial intervals.

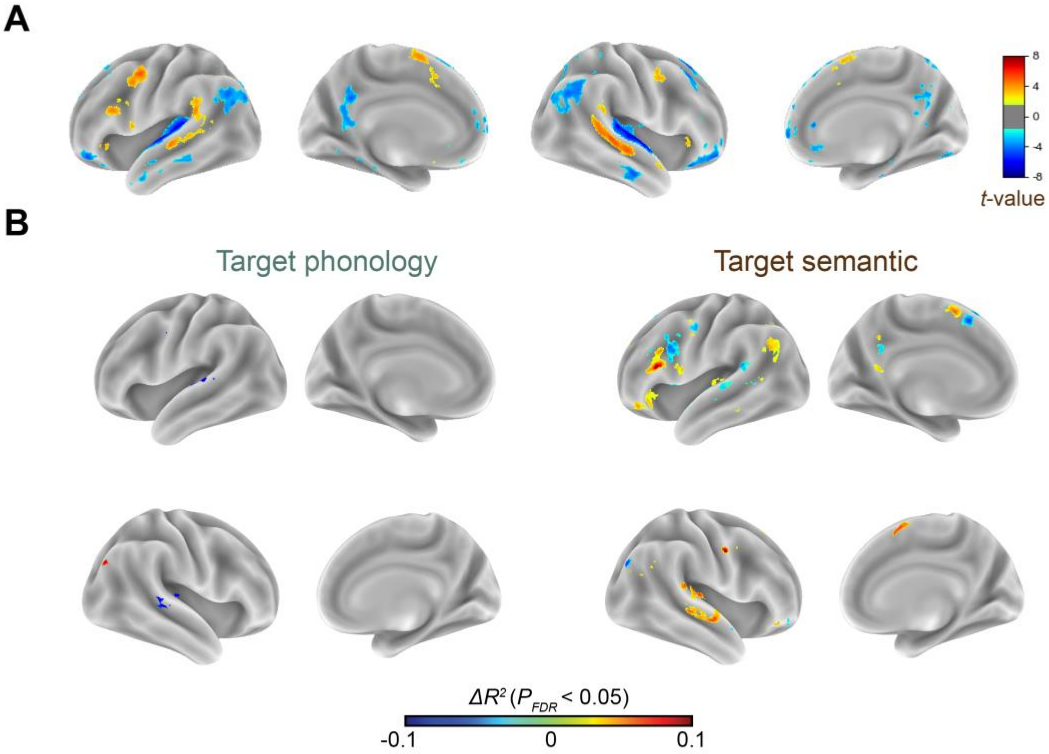


**Figure 2. Sensory omission alters cortical activation and enhances word-specific semantic representations. (A)** Whole-brain univariate contrast between the Missing and Expected conditions. The Missing condition elicited greater BOLD responses in the superior temporal gyrus, precentral gyrus, and dorsomedial prefrontal cortex, whereas the Expected condition elicited greater responses in primary auditory cortex. Warm and cool colors indicate greater responses in the Missing and Expected conditions, respectively. The color scale represents $t$ values. **(B)** Surface-based searchlight representational similarity analysis (RSA) revealed stronger representations of target-word phonology in primary auditory cortex in the Expected condition, but stronger representations of target-word semantics in the angular gyrus and inferior frontal gyrus in the Missing condition. Maps show Missing − Expected differences in the unique variance explained ($\Delta R^2$) by target-word phonology (left) and semantics (right), after accounting for the other linguistic predictors, including whole-idiom semantics. Warm and cool colors indicate greater $\Delta R^2$ in the Missing and Expected conditions, respectively. Results are thresholded at FDR-corrected $q < 0.05$ within the univariate mask.

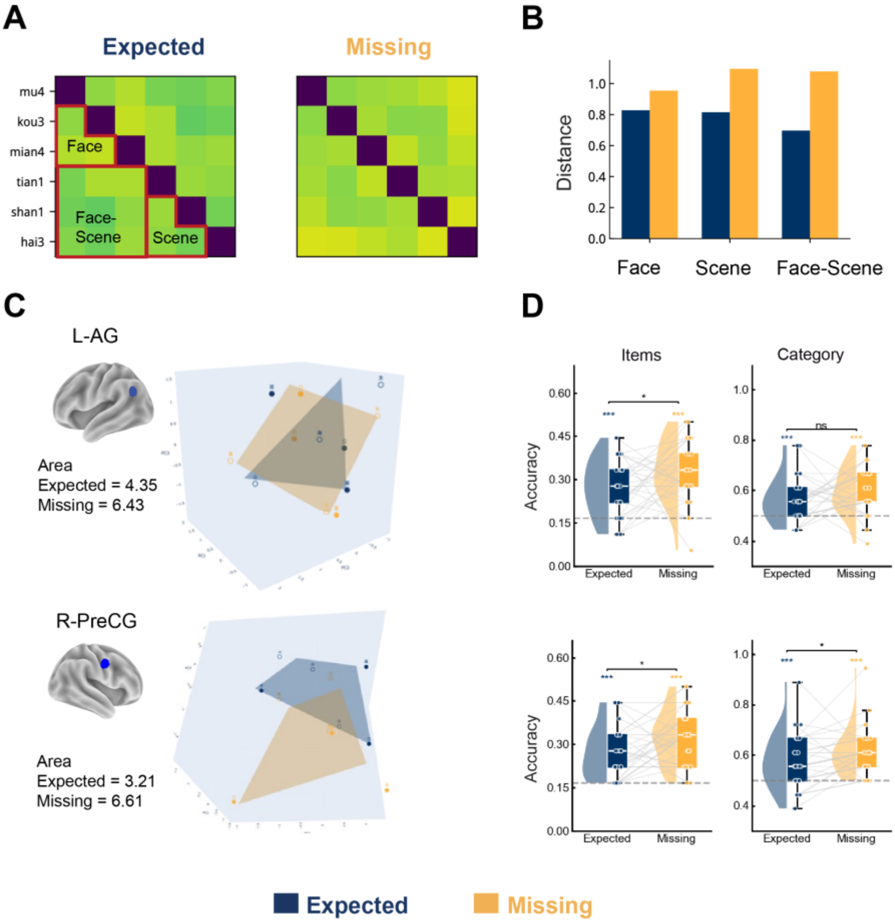

**Figure 3. Sensory omission increases the separation and discriminability of target-word representations. (A)** Neural representational dissimilarity matrices (RDMs) for the six target words in the left angular gyrus (L-AG). Red outlines indicate within-category and between-category word pairs. Mean dissimilarity did not differ significantly between conditions. **(B)** Target-word representations showed greater separation in the Missing condition than in the Expected condition, both within and between semantic categories. **(C)** The Missing condition exhibited larger representational spaces in the L-AG and right precentral gyrus (R-PreCG), as reflected by greater convex-hull surface areas. **(D)** Decoding accuracy for target-word identity and semantic category was generally higher in the Missing condition, although not all comparisons reached statistical significance. Dashed lines indicate chance-level accuracy. Blue and orange denote the Expected and Missing conditions, respectively.

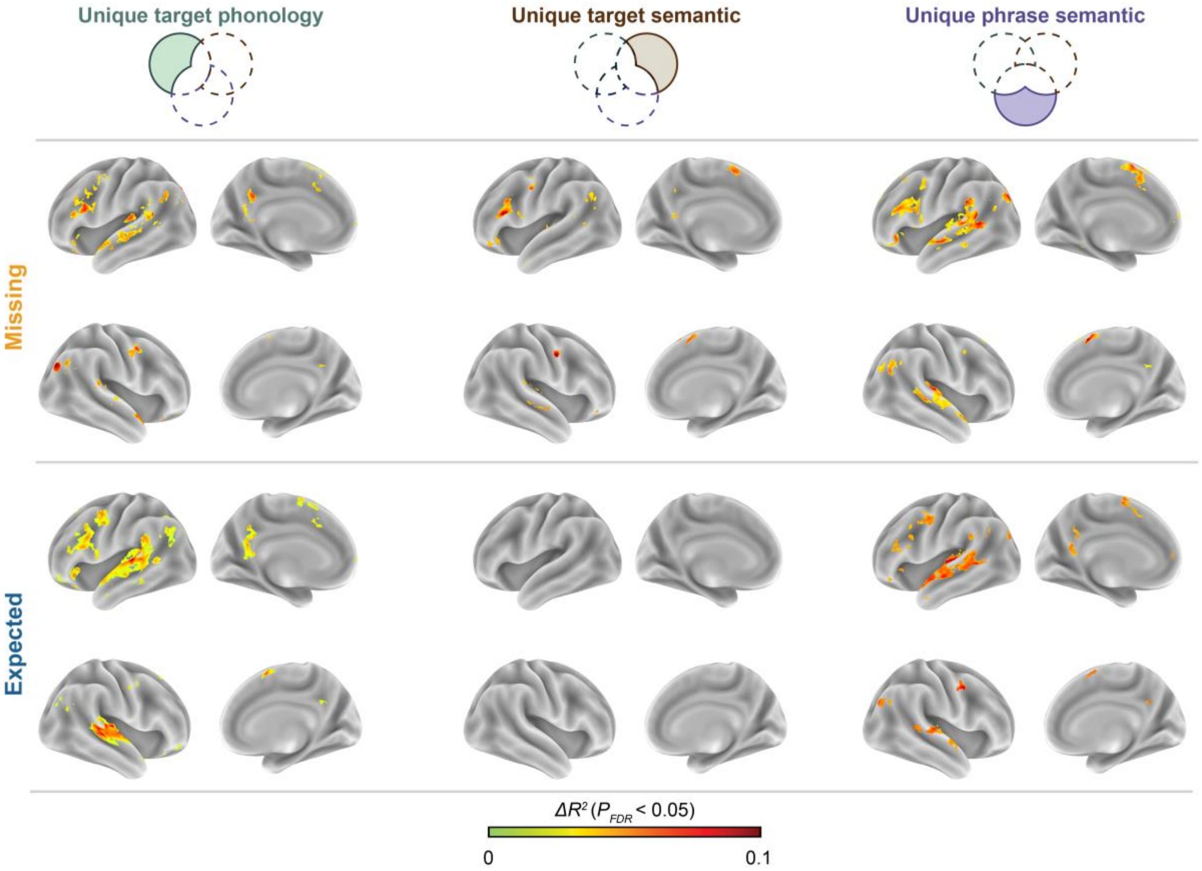



**Figure S1. Unique contributions of target-word phonology, target-word semantics, and whole-idiom semantics in the Missing and Expected conditions.** From left to right, the shaded regions in the diagrams indicate the variance uniquely explained by each predictor in the surface-based searchlight representational similarity analysis. The upper and lower panels show the Missing (final character omitted) and Expected (final character heard) conditions, respectively. Within each panel, the left hemisphere is shown above the right, with lateral and medial views side by side. Colors indicate the increase in explained variance ($\Delta R^2$) when the indicated predictor was added to a model containing the other two predictors. Colored vertices survived false discovery rate correction across vertices within the univariate mask ($P < 0.05$, FDR-corrected).
